# Binding anti-interferon auto-antibodies are common in people living with HIV on effective anti-retroviral therapy but do not associate with HIV-related outcomes or autoimmunity

**DOI:** 10.64898/2026.12.04.771354

**Authors:** Siyi Liu, Olivia Payne, Chloe Rees-Spear, Sarah Griffith, Kelly da Costa, Hannah Bradford, Claudia Mauri, James Brown, Marc Lipman, Laura E McCoy, Dimitra Peppa, Douglas L Fink

**Affiliations:** Institute of Infection, Immunity and Transplantation, University College London, London, UK; Royal Free London NHS Foundation Trust, London, UK; UCL Respiratory, University College London, London, UK; Mortimer Market Clinic, Central Northwest London NHS Foundation Trust, London, UK; Department of HIV Medicine, Royal Free London NHS Foundation Trust, London, UK

## Abstract

Anti-interferon auto-antibodies (anti-IFN auto-abs) can impair anti-viral immune signalling but their prevalence and impact in people living with HIV (PLWH) is unclear. We measured auto-abs against representative type I, type II and type III IFNs in 177 PLWH adults and 119 HIV-negative controls, and assessed function using *in vitro* IFN reporter assays. PLWH had increased prevalence of binding anti-IFN auto-ab across all IFN sub-types, with 13.0% of PLWH positive for all four anti-IFN auto-abs tested compared with 0.8% of HIV-negative controls. In the study population HIV status remained associated with anti-IFN auto-ab seropositivity after adjustment for age group, sex, ethnicity and sampling year (adjusted OR 3.44, 95% CI 1.40–8.48; p = 0.007; n = 235). Despite this only a single PLWH demonstrated serum neutralisation of IFNα signalling *in vitro*. No sera from anti-IFNγ auto-ab-positive PLWH neutralised IFNγ signalling in vitro. Anti-IFNα2A, anti-IFNω and mean anti-IFN auto-ab levels demonstrated weak positive correlations with historical peak HIV-1 viral load but with no other HIV-related clinical outcomes. Mean nadir CD4+ T cell counts were lower in anti-IFNα2A auto-ab-positive PLWH compared to auto-ab-negative participants, but this difference was not statistically significant. Anti-IFNα auto-ab levels were lower in natural HIV controllers than PLWH suppressed on ART. We found no statistically significant association between viral hepatitis, herpes or respiratory virus outcomes and auto-ab status in PLWH. Compared to PLWH without detectable auto-ab, PLWH with detectable anti-IFN auto-ab did not demonstrate increased serum polyreactivity or significant differences in cellular immunophenotypes. These findings suggest that anti-IFN auto-ab are unlikely to represent a major cause for poor outcomes in PLWH established on effective ART but may represent a feature of immune dysregulation in PLWH who have experienced advanced HIV infection.

**Summary:** People living with HIV (PLWH) have a higher prevalence of anti-interferon auto-antibodies (anti-IFN auto-abs) compared to HIV-negative populations. However, the vast majority of these auto-ab do not block IFN signalling *in vitro* and do not associate with other autoimmune cellular or humoral immunophenotypes, or clinical outcomes.

## Introduction

Interferons (IFNs) are central mediators of anti-viral immunity and link early innate sensing to downstream adaptive immune responses. The IFN family comprises type I, type II and type III IFNs, which share anti-pathogen effects but differ in receptor use, cellular distribution and inflammatory consequences. Type I IFNs (T1IFNs), including 13 partially homologous IFNα subtypes, a single IFNβ, as well as several other poorly defined single gene products including IFNε, IFNκ, and IFNω, signal through the IFNAR1 and IFNAR2 receptor complex. Type III IFNs, IFNλ 1 to IFNλ 4, signal through IFNLR1 and IL10R-β and have a more restricted receptor distribution, particularly at epithelial and mucosal barriers. Both pathways activate JAK and STAT signalling, and drive interferon-stimulated genes (ISGs) that limit viral replication. By contrast, IFNγ is the sole type II IFN. It signals through IFNGR1 and IFNGR2, promotes STAT1 dependent transcription, activates macrophages and supports cellular immunity against intracellular pathogens (McNab et al., 2015; Lazear et al., 2019).

High blood levels of T1IFN are detectable during acute HIV and simian immunodeficiency virus (SIV) infections *in vivo* (Stacey et al., 2009; Abel et al., 2005). T1IFNs induce restriction factors that inhibit several stages of the HIV life cycle, including APOBEC proteins, MX2, OAS1, SAMHD1 and ISG15 (Doyle et al., 2015). HIV deploys multiple strategies for evading IFN induction or antagonism of these anti-viral products of ISGs. *In vivo*, neither endogenous IFN induced by infection nor exogenous IFN therapy sustains suppression of HIV in the absence of anti-retroviral therapy (ART), although T1IFN may reduce HIV-1 DNA integration and therefore reservoir size (Stacey et al., 2009; Hardy et al., 2013; Azzoni et al., 2013; Zhu et al., 2026). Despite virological suppression with ART, during chronic HIV infection sustained IFN pathway activity has also been linked to impaired CD4+ T cell recovery and pro-inflammatory immune activation (Fernandez et al., 2011; Lederman et al., 2011; Doyle et al., 2015; Plaçais et al., 2025).

During the COVID-19 pandemic neutralising anti-T1IFN auto-abs emerged as a common cause of impaired anti-viral defence in individuals without overt clinical autoimmune diseases. Auto-abs that neutralise IFNα2a and IFNω were found in up to 20% of adults with life-threatening COVID-19 pneumonia and were associated with reduced anti-viral ISG expression and higher SARS-CoV-2 viral loads (Bastard et al., 2020; Bastard et al., 2021). Limited observational data suggest prevalence of anti-T1IFN auto-ab increases with age and have also been reported in patients with severe breakthrough COVID-19 despite appropriate vaccine-induced antibody responses (Bastard et al., 2021; Bastard et al., 2023; Manry et al., 2022). More recently, anti-T1IFN auto-abs have been linked to impaired control of diverse viruses during both acute and chronic infection (Gervais et al., 2023; Fink et al., 2025; Hill et al., 2026). Auto-abs against IFNγ increase susceptibility to mycobacteria and fungal pathogens (Lin et al., 2016; Hill et al., 2026). In humanised murine models of HIV infection, T1IFN blockade in conjunction with ART is associated with more accelerated viral suppression and reduced HIV reservoir size (Zhen et al., 2017). In contrast, in non-human primate SIV challenge models, T1IFN blockade in the absence of ART is associated with higher viral loads and more rapid decline of CD4+ T cells (Sandler et al., 2014). Three studies have assessed anti-T1IFN auto-abs in PLWH. One sub-study of the Swiss HIV Cohort detected neutralising anti-T1IFN auto-ab in 1.9% of virologically-suppressed PLWH, including against IFNα2, IFNβ and/or IFNω (Fernbach et al., 2024). In longitudinal analyses of the anti-T1IFN auto-ab positive group, auto-ab were associated with increasing age, clinical history of herpes zoster virus infection and prior antinuclear antigen (ANA) test positivity. In a second cross-sectional study of European and USA cohorts of PLWH, including ART-naïve individuals, neutralising anti-IFNω auto-ab were detected in 0.82% (5/610) of PLWH, whereas no neutralising auto-ab against IFNα2 or IFNβ were detected (Jensen et al., 2026). In contrast, in a small Italian single-centre cross-sectional study, binding anti-T1IFN auto-abs against IFNα2 and/or IFNω were detected in 11.6% of PLWH (Imberti et al., 2023). Despite these data it remains unclear if anti-IFN auto-ab in PLWH alter the trajectories of HIV infection (including HIV reservoir size), immune activation, and outcomes of co-infection including with opportunistic pathogens. There are no published studies reporting anti-T2 or T3IFN auto-abs in PLWH, nor any immunophenotyping of anti-IFN auto-ab positive PLWH.

The immunopathogenesis of anti-IFN auto-ab in the general population is inferred from autoimmune diseases. Potent type I IFN auto-abs are a hallmark of AIRE deficiency in autoimmune polyendocrine syndrome type 1, where defective central tolerance permits the survival of high affinity auto-reactive clones (Kisand et al., 2008; Meyer et al., 2016). In systemic lupus erythematosus (SLE), high levels of systemic T1IFN are associated with dysregulated germinal centre (GC) and T follicular helper cell responses promoting auto-ab production, including anti-dsDNA and anti-IFN specificities (Gupta et al., 2016). Neutralising anti-IFN auto-abs in people with SLE are associated with reduced IFN pathway activity and quiescent disease (Bradford et al., 2023). A single study has compared the molecular and cellular immunophenotypes of B cells from SLE and AIRE deficiency patients to individuals without overt clinical primary immunodeficiency or autoimmunity who experienced severe COVID-19 owing to neutralising anti-T1IFN auto-ab. All three groups shared evidence of GC-derived long-lived memory B cell (MBC) populations suggestive of breakdown of T cell tolerance to T1IFNs. It is hypothesised that the association between increasing age and anti-IFN auto-ab prevalence is explained by age-related thymic involution leading to impaired thymic negative selection and auto-reactive lymphocyte survival with subsequent auto-ab production (Fournier et al., 2026). Prolonged HIV viraemia is associated with impaired thymic output, so this is particularly relevant to PLWH (Guedes et al., 2024). Another possibility is that viral infection reveals an acquired defect of B cell tolerance in older individuals, resulting in the extrafollicular expansion of unpurged autoreactive naive B cells, a phenomenon correlated with COVID-19 severity (Woodruff et al., 2022). These questions are biologically relevant as anti-IFN auto-abs may be seen as a first robust marker of thymic tolerance deficits and medically important, due to their frequency in the general population and the growing range of life-threatening viral infections shown to be associated with them.

Here, in PLWH we investigated the prevalence, function and clinical associations of auto-ab against all IFN sub-types for the first time. Specifically, we asked whether these antibodies neutralise IFN signalling, whether anti-IFN auto-ab positive participants share classical autoimmune disease, and whether they associate with distinct clinical phenotypes.

## Results

### Participant characteristics

The study included 177 PLWH and 119 HIV-negative controls (Table 1). Median age was slightly lower in PLWH than in HIV-negative controls (51.0 years [IQR 42.8–57.0] versus 54.0 years [IQR 47.0–64.6]; p = 0.016). Sex and ethnicity distributions differed between groups (both p < 0.0001; Table 1). ART status at the time of blood sampling was available for 153/177 PLWH; among these, 123/153 (80.4%) were receiving ART and 30/153 (19.6%) were not receiving ART. Clinical subgroups included one participant recorded as an elite controller (0.6%) and 12 recorded as long-term non-progressors (6.8%). For the analyses presented here, these 13 participants are grouped as “natural HIV controllers”.

**Table 1.**
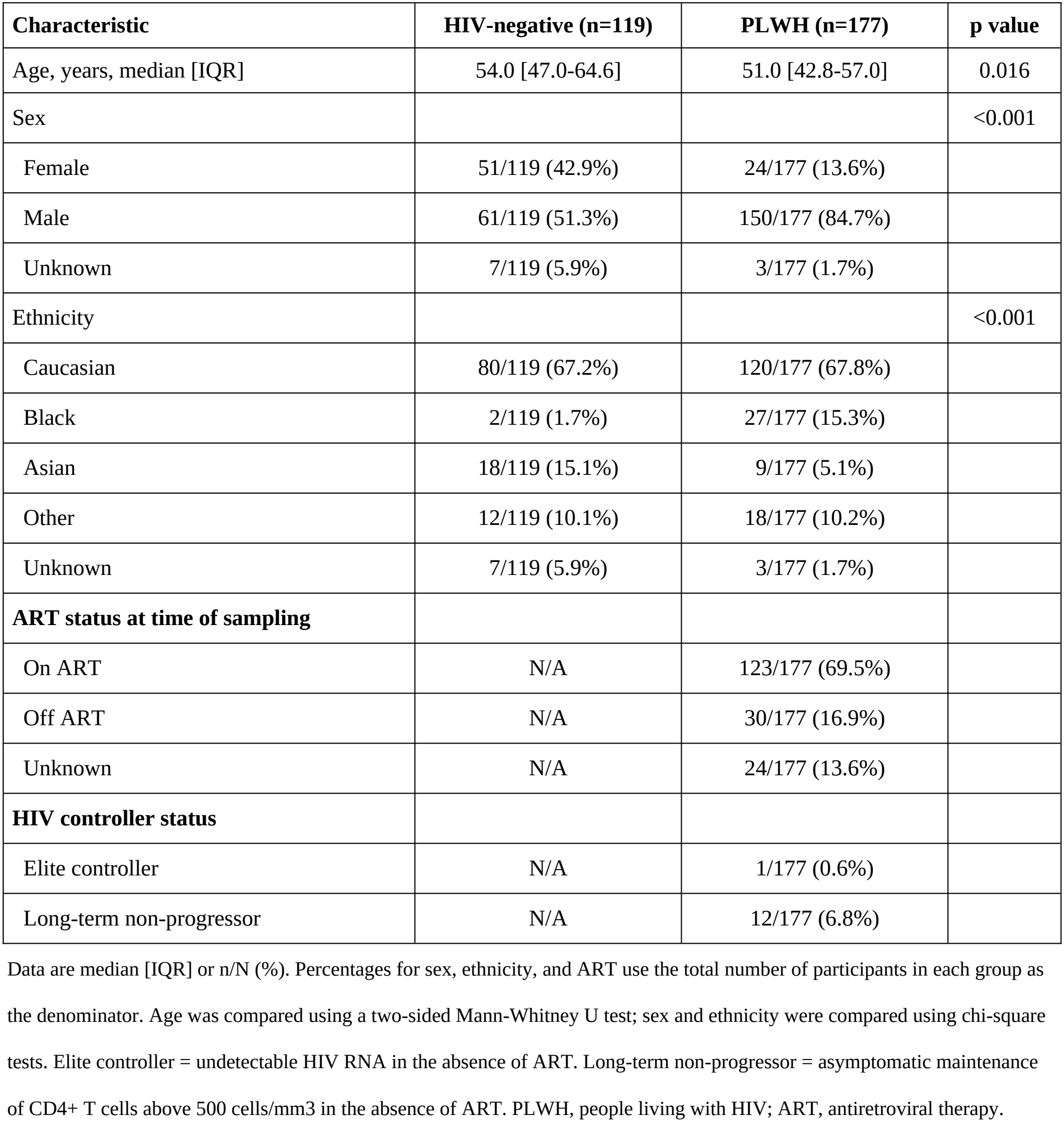
Participant characteristics by HIV status.

| **Characteristic** | **HIV-negative (n=119)** | **PLWH (n=177)** | **p value** |
|---|---|---|---|
| Age, years, median [IQR] | 54.0 [47.0-64.6] | 51.0 [42.8-57.0] | 0.016 |
| Sex |  |  | <0.001 |
| Female | 51/119 (42.9%) | 24/177 (13.6%) |  |
| Male | 61/119 (51.3%) | 150/177 (84.7%) |  |
| Unknown | 7/119 (5.9%) | 3/177 (1.7%) |  |
| Ethnicity |  |  | <0.001 |
| Caucasian | 80/119 (67.2%) | 120/177 (67.8%) |  |
| Black | 2/119 (1.7%) | 27/177 (15.3%) |  |
| Asian | 18/119 (15.1%) | 9/177 (5.1%) |  |
| Other | 12/119 (10.1%) | 18/177 (10.2%) |  |
| Unknown | 7/119 (5.9%) | 3/177 (1.7%) |  |
| **ART status at time of sampling** |  |  |  |
| On ART | N/A | 123/177 (69.5%) |  |
| Off ART | N/A | 30/177 (16.9%) |  |
| Unknown | N/A | 24/177 (13.6%) |  |
| **HIV controller status** |  |  |  |
| Elite controller | N/A | 1/177 (0.6%) |  |
| Long-term non-progressor | N/A | 12/177 (6.8%) |  |

Data are median [IQR] or n/N (%). Percentages for sex, ethnicity, and ART use the total number of participants in each group as the denominator. Age was compared using a two-sided Mann-Whitney U test; sex and ethnicity were compared using chi-square tests. Elite controller = undetectable HIV RNA in the absence of ART. Long-term non-progressor = asymptomatic maintenance of CD4+ T cells above 500 cells/mm3 in the absence of ART. PLWH, people living with HIV; ART, antiretroviral therapy.

### Anti-interferon auto-antibodies are common in PLWH

We compared the prevalence of binding anti-IFN auto-abs between PLWH, HIV-negative controls and SLE patients using a Gyrolab immunoassay targeting representative type I (IFNα2A, IFNω), type II (IFNγ) and type III (IFNλ1) IFNs (Figure 1A). Both the prevalence above the cut-off for positivity and median level of auto-abs against all IFN sub-types were higher for PLWH compared to HIV-negative individuals (Figure 1A). Anti-IFNα2A auto-abs were detected in 6/119 HIV-negative controls (5.0%), 40/177 PLWH (22.6%) and 15/20 SLE comparators (75.0%). Anti-IFNω auto-abs were detected in 6/119 (5.0%), 29/177 (16.4%) and 17/20 (85.0%), respectively. Anti-IFNγ auto-abs were detected in 8/119 (6.7%), 61/177 (34.5%) and 16/20 (80.0%), and anti-IFNλ1 auto-abs in 6/119 (5.0%), 45/177 (25.4%) and 15/20 (75.0%), respectively (Figure 1A). PLWH also showed greater concordance of auto-ab reactivity across multiple IFN sub-types: 23/177 PLWH (13.0%) carried auto-abs against all four IFN subtypes tested, compared with 1/119 HIV-negative controls (0.8%) and 14/20 SLE comparators (70.0%; Figure 1B). In multivariable logistic regression adjusting for age group (>65 versus ≤65 years), sex, ethnicity and sampling year, HIV-positive status remained associated with type I IFN auto-ab positivity compared with HIV-negative status (adjusted odds ratio 3.44, 95% CI 1.40–8.48; p = 0.007; n = 235). Age, sex and ethnicity were not significantly associated with positivity in this model. (Figure 1C).

**Figure 1.**
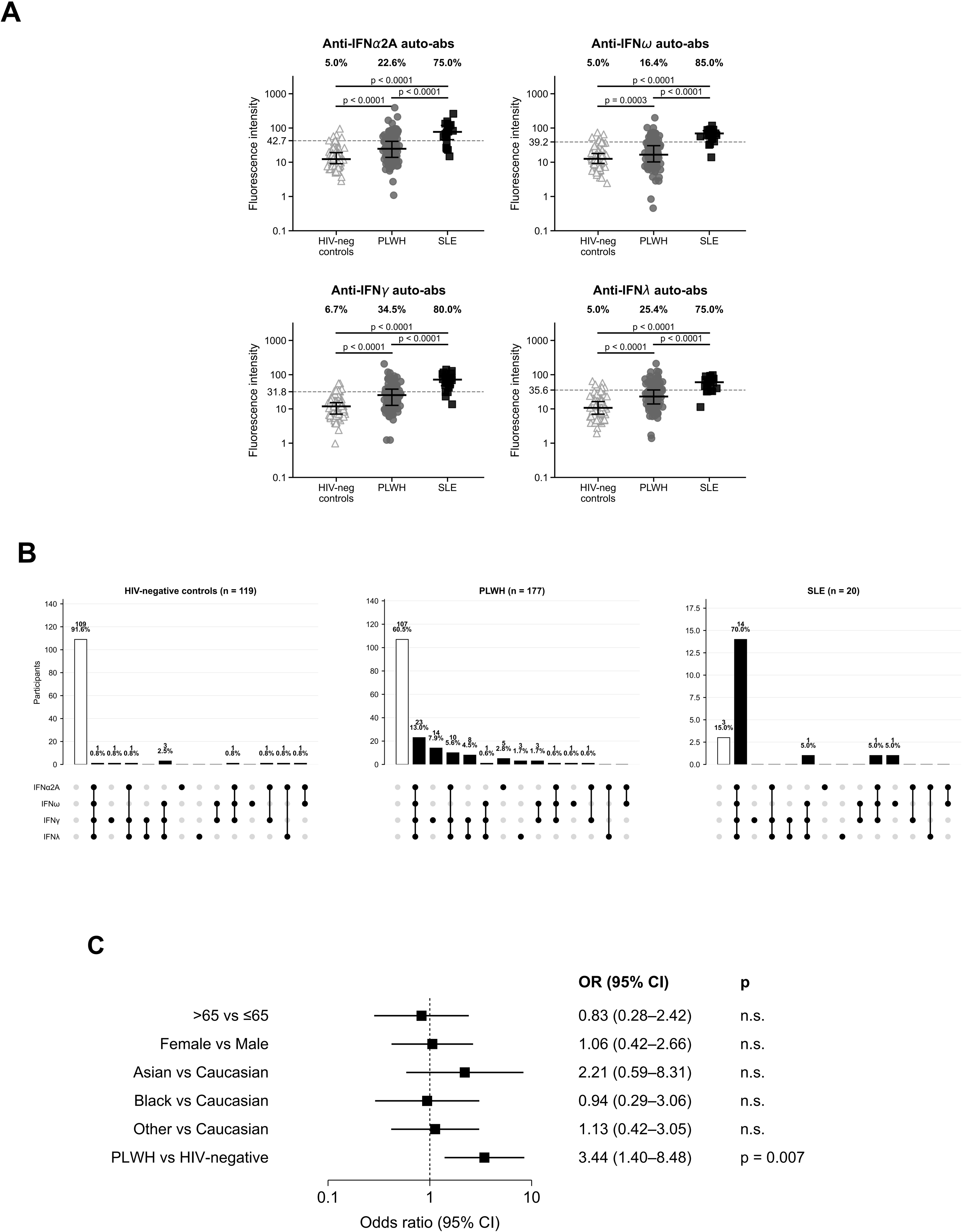
Anti-IFN autoantibodies are increased in people living with HIV. (A) Serum binding autoantibodies against IFNα2A, IFNω, IFNγ and IFNλ1 were measured by Gyrolab in HIV-negative controls (HC; n = 119), people living with HIV (PLWH; n = 177) and participants with systemic lupus erythematosus (SLE; n = 20). All participants with available binding data were included. Horizontal lines indicate medians and interquartile ranges. Grey dashed lines denote assay-specific positivity thresholds: IFNα2A, 42.67; IFNω, 39.18; IFNγ, 31.77; and IFNλ1, 35.56. Percentages indicate the proportion of participants exceeding each threshold. Pairwise comparisons were performed using two-sided Mann–Whitney U tests. (B) UpSet plots showing the distribution and overlap of autoantibody positivity across the four IFN specificities. Bars indicate participant counts, with percentages calculated within each group; connected dots identify the corresponding combinations of IFN specificities. Autoantibodies against all four IFNs were detected in 1/119 HC (0.8%), 23/177 PLWH (13.0%) and 14/20 participants with SLE (70.0%). (C) Multivariable logistic regression of type I IFN binding autoantibody positivity among HC and PLWH with complete covariate and sampling-year data (n = 235), adjusted for age group (>65 versus ≤65 years), sex, ethnicity, HIV status and sampling year. Estimates for age group, sex, ethnicity and HIV status are shown. Squares indicate adjusted odds ratios (ORs), horizontal lines indicate 95% confidence intervals (CIs), and the vertical dashed line denotes OR = 1. HIV infection was associated with increased odds of type I IFN binding autoantibody positivity (adjusted OR, 3.44; 95% CI, 1.40–8.48; p = 0.007). n.s., not significant.

### IFNα signalling is reduced in PLWH with detectable anti-IFNα2A auto-abs

To determine whether binding anti-IFN auto-abs were associated with impaired IFN signalling, we performed reporter assays using HEK293 cells carrying IFN pathway-specific reporter systems. HIV-negative control samples were compared with PLWH who had detectable binding auto-abs against the corresponding IFN sub-type (Figure 2; Supplementary Figure 1). SLE patient sera with known neutralising anti-IFN auto-ab were used as controls for signalling assays. Residual *in vitro* IFNα signalling was lower in the presence of serum from anti-IFNα2A auto-ab-positive PLWH than from HIV-negative controls (median 82.0% [IQR 75.2–95.7%] versus 93.7% [IQR 88.6–101.4%]; p < 0.001; Figure 2A). However using a stringent exploratory threshold of ≤15% residual IFNα signalling, neutralisation of IFNα signalling was detected in a single PLWH (1/28 auto-ab-positive (3.6%)) and 0/74 HIV-negative controls, without a significant difference in frequency (Fisher’s exact p = 0.27; Figure 2B). The participant living with HIV with neutralising auto-ab was diagnosed with advanced HIV infection with high HIV-1 viral load (578,000 HIV-1 RNA copies/ml), high EBV viral load (350,000 IU/ml) and evidence of past HBV infection (anti-HBc and anti-HBs abs positive) detected at the time of diagnosis, 23 years prior to serum sampling for auto-ab testing in this study (Supplementary Table 1). Unfortunately, no earlier serum sample was available for testing to determine the chronicity of auto-ab positivity and neutralisation.

**Figure 2.**
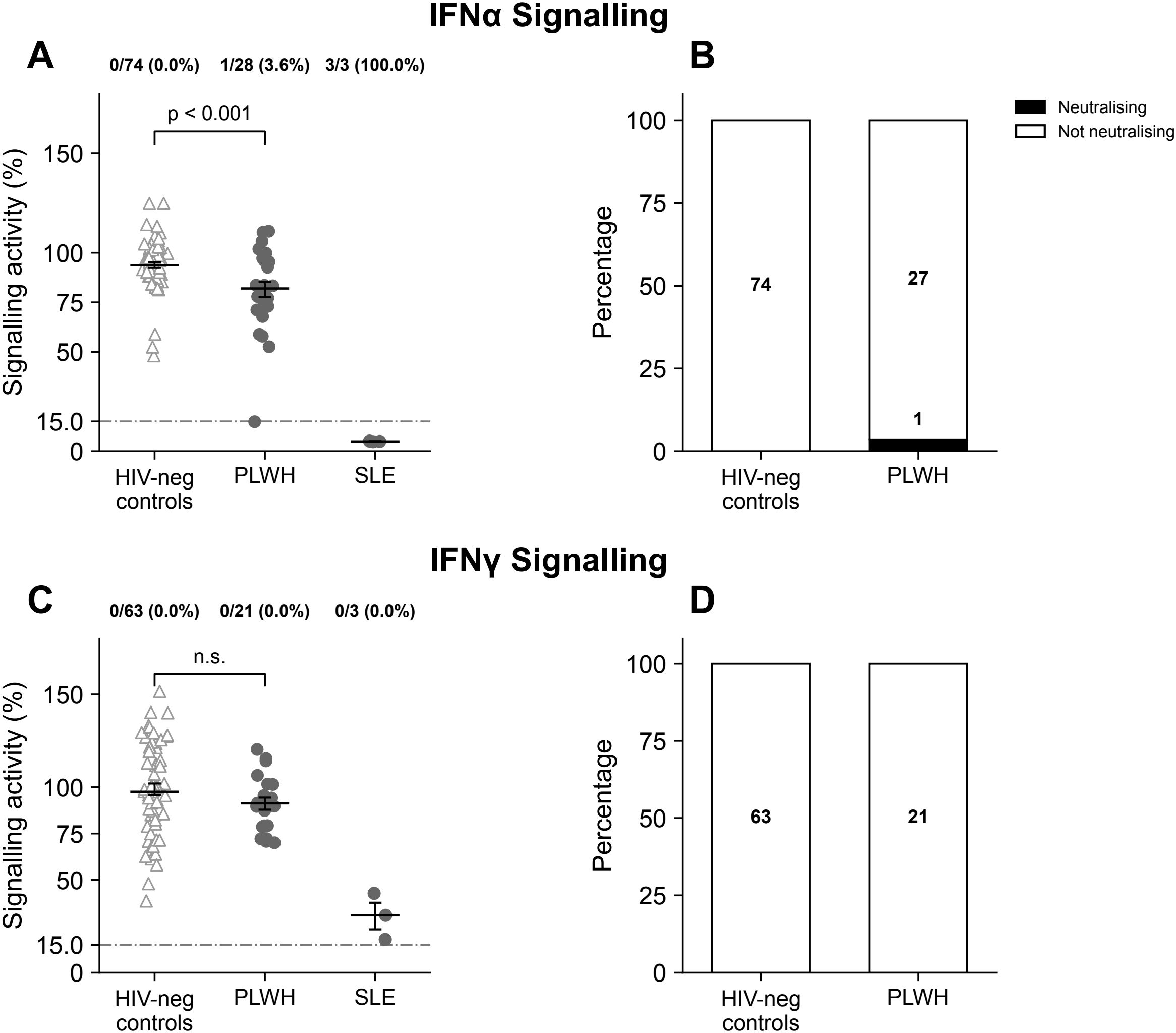
Neutralising anti-IFN activity in PLWH with detectable IFN-binding autoantibodies. (A) Residual IFNα signalling following incubation with participant serum and IFN stimulation in reporter assays. HIV-negative controls with available reporter data were included irrespective of binding autoantibody status (n = 74); PLWH were included on the basis of anti-IFNα2A binding positivity by Gyrolab (n = 28). Three historical systemic lupus erythematosus (SLE) samples selected for high anti-IFNα binding levels and assayed separately are also shown. Each point represents the mean activity for an individual participant. Horizontal black lines indicate medians, and vertical error bars indicate mean ± SEM. The grey dash-dotted line denotes the operational neutralisation threshold of ≤15% residual signalling. Fractions above the plot indicate the number and percentage of samples meeting this threshold. Residual IFNα signalling was lower in PLWH than in controls (two-sided Mann–Whitney U test, p < 0.001). All three SLE samples met the neutralisation threshold. (B) Proportions of HIV-negative controls and anti-IFNα2A binding-positive PLWH classified as neutralising (black) or non-neutralising (white). IFNα neutralising activity was detected in 0/74 controls (0.0%) and 1/28 PLWH (3.6%). Numbers within bars indicate sample counts; SLE samples are omitted. (C) Residual IFNγ signalling in HIV-negative controls (n = 63) and anti-IFNγ binding-positive PLWH (n = 21). Three separately assayed historical SLE samples with the lowest low-dose IFNγ signalling activity among 20 SLE samples are also shown. These samples were selected independently of those used for the IFNα assay. Plot symbols, summary measures and the ≤15% neutralisation threshold are as described in A. Residual IFNγ signalling did not differ significantly between controls and PLWH (two-sided Mann–Whitney U test). None of the SLE samples met the neutralisation threshold. SLE samples were excluded from statistical comparisons in A and C. (D) Proportions of HIV-negative controls and anti-IFNγ binding-positive PLWH classified as neutralising or non-neutralising, displayed as in B. No samples met the neutralisation threshold (0/63 controls and 0/21 PLWH). n.s., not significant; SEM, standard error of the mean.

Residual IFNγ signalling did not differ significantly between anti-IFNγ binding auto-ab-positive PLWH and HIV-negative controls (median 91.3% [IQR 79.2–101.5%], n = 21, versus 97.6% [IQR 85.1–120.2%], n = 63; p = 0.12; Figure 2C). No samples in either group met the threshold of ≤15% for neutralisation (Figure 2D). None of SLE patient control serum samples met this threshold although residual IFNγ signalling was lower for these samples (Figure 2C).

### Participants with anti-IFN auto-abs show no clear humoral or cellular autoimmunity immunophenotype

We next assessed whether PLWH with binding auto-abs against all four tested IFN specificities demonstrated features of humoral or cellular autoimmunity. The serum polyreactivity analysis included 20 PLWH with detectable binding auto-abs against IFNα2A, IFNω, IFNγ and IFNλ1 and 17 PLWH negative for all four IFN subtypes. These groups showed no significant differences in IgG reactivity to flagellin, double-stranded DNA, insulin, lipopolysaccharide or cardiolipin (Figure 3A). Immune-cell phenotyping was performed in a subset of 11 PLWH: six positive for all four IFN specificities and five negative for all four. Frequencies of measured B cell and T cell subsets were comparable between groups (Figures 3B-M).

**Figure 3.**
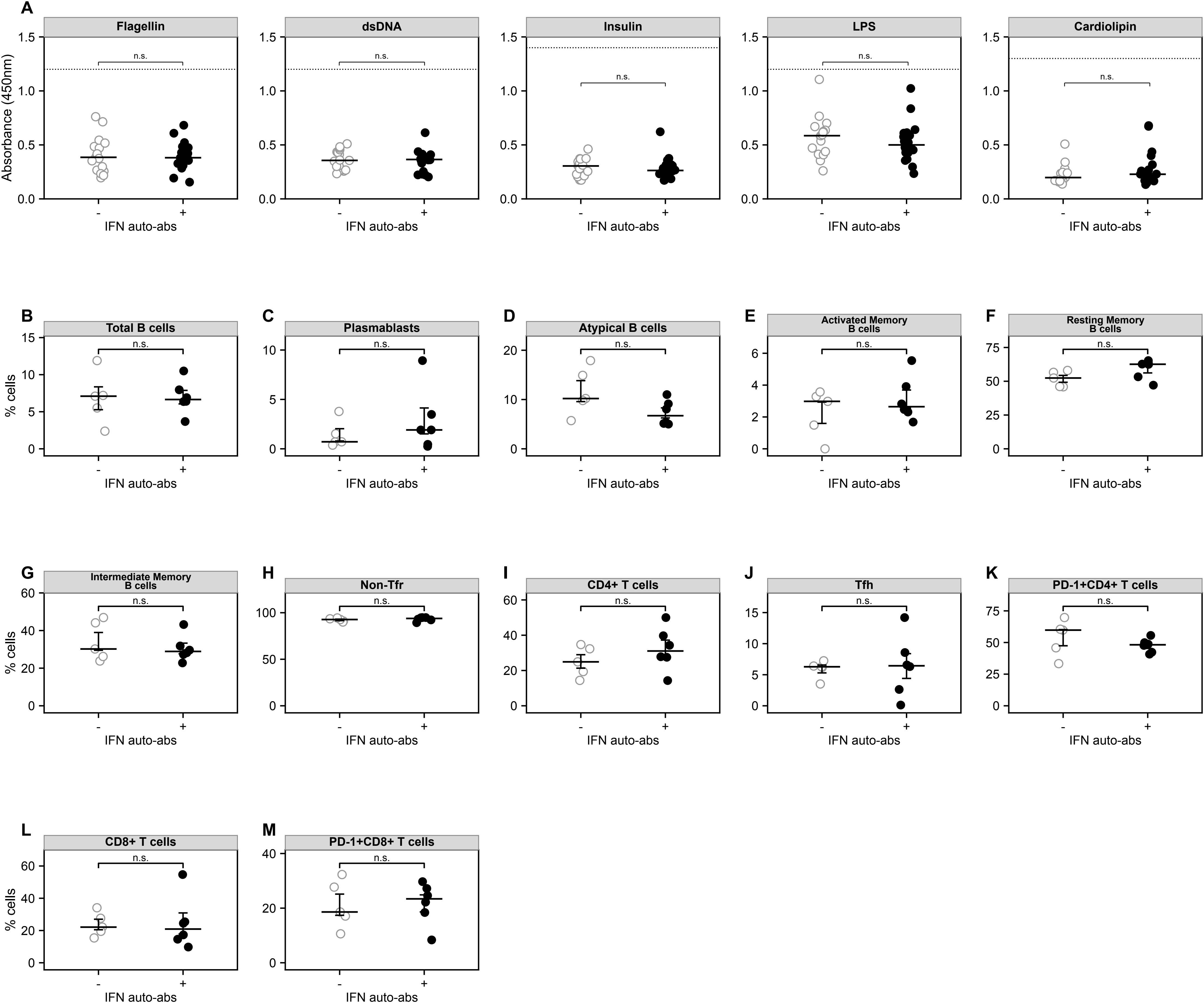
Serum polyreactivity and cellular immunophenotypes in PLWH stratified by IFN autoantibody status. (A) Serum IgG reactivity against flagellin, double stranded DNA (dsDNA), insulin, lipopolysaccharide (LPS) and cardiolipin was measured by ELISA in PLWH negative (n = 17) or positive (n = 20) for binding autoantibodies against all four IFN specificities tested: IFNα2A, IFNω, IFNγ and IFNλ1. Autoantibody status was defined using specificity-specific Gyrolab positivity thresholds. Dotted horizontal lines denote ELISA positivity thresholds. (B-M) Flow cytometric frequencies of total B cells (B), plasmablasts (C), atypical memory B cells (D), activated memory B cells (E), resting memory B cells (F), intermediate memory B cells (G), non-T follicular regulatory (non-Tfr) cells (H), CD4+ T cells (I), circulating T follicular helper (Tfh) cells (J), PD-1+ CD4+ T cells (K), CD8+ T cells (L) and PD-1+ CD8+ T cells (M). Analyses included PLWH negative (n = 5) or positive (n = 6) for all four IFN autoantibody specificities with available flow-cytometry data. Non-Tfr cells were defined as CXCR5+ CD4+ T cells excluding CD25+ CD127− Tfr cells; circulating Tfh cells were defined as CXCR5+ CD4+ T cells. Population definitions and representative gating strategies are provided in Supplementary Figures 3 and 4; antibody panels are listed in Supplementary Tables 3 and 4. Each point represents an individual participant; open grey and filled black circles indicate IFN autoantibody-negative and -positive PLWH, respectively. Horizontal lines indicate medians, and vertical error bars in B-M indicate mean ± SEM. Comparisons were performed using two-sided Mann-Whitney U tests. n.s., not significant; SEM, standard error of the mean.

Because chronic type I IFN activity has been implicated in autoimmune immunological remodelling, including dendritic-cell differentiation, autoreactive T cell activation and differentiation of B cells into auto-ab-producing plasma cells (Blanco et al., 2001; Jego et al., 2003), we specifically examined lymphocyte subsets associated with clinical autoimmunity. Frequencies of plasmablasts, atypical B cells and T follicular helper cells were not increased in anti-IFN auto-ab-positive PLWH (Figures 3C, D and J). Similarly, given previous associations between systemic type I IFN activity and T cell exhaustion during HIV infection (Cheng et al., 2017; Zhen et al., 2017), we assessed PD-1-expressing T cells. Anti-IFN auto-ab status was not associated with differences in PD-1+ CD4+ or PD-1+ CD8+ T cell frequencies (Figures 3K and M). Overall, these data did not identify a distinct autoimmune serological or lymphocyte immunophenotype among anti-IFN auto-ab-positive PLWH.

### Anti-IFN auto-ab carriage shows limited associations with HIV clinical parameters

We analysed HIV clinical and virological parameters among PLWH stratified by anti-IFNα2A binding auto-ab status, excluding natural HIV controllers. Anti-IFNα2A auto-ab-positive participants had lower median nadir CD4+ T cell counts than auto-ab-negative participants (254 [IQR 130–300] versus 352 [IQR 155–536] cells/mm3), although this did not reach statistical significance (p = 0.0522; Figure 4A). Most recent CD4+ T cell count and peak HIV-1 viral load did not differ significantly by anti-IFNα2A auto-ab status (Figures 4B and 4C). Peak viral-load analyses used the highest recorded blood HIV-1 RNA measurement for each participant at any time. However, dates for peak viral-load were not available to report interval between peak HIV-1 viral load and serum testing for auto-ab in this study.

**Figure 4.**
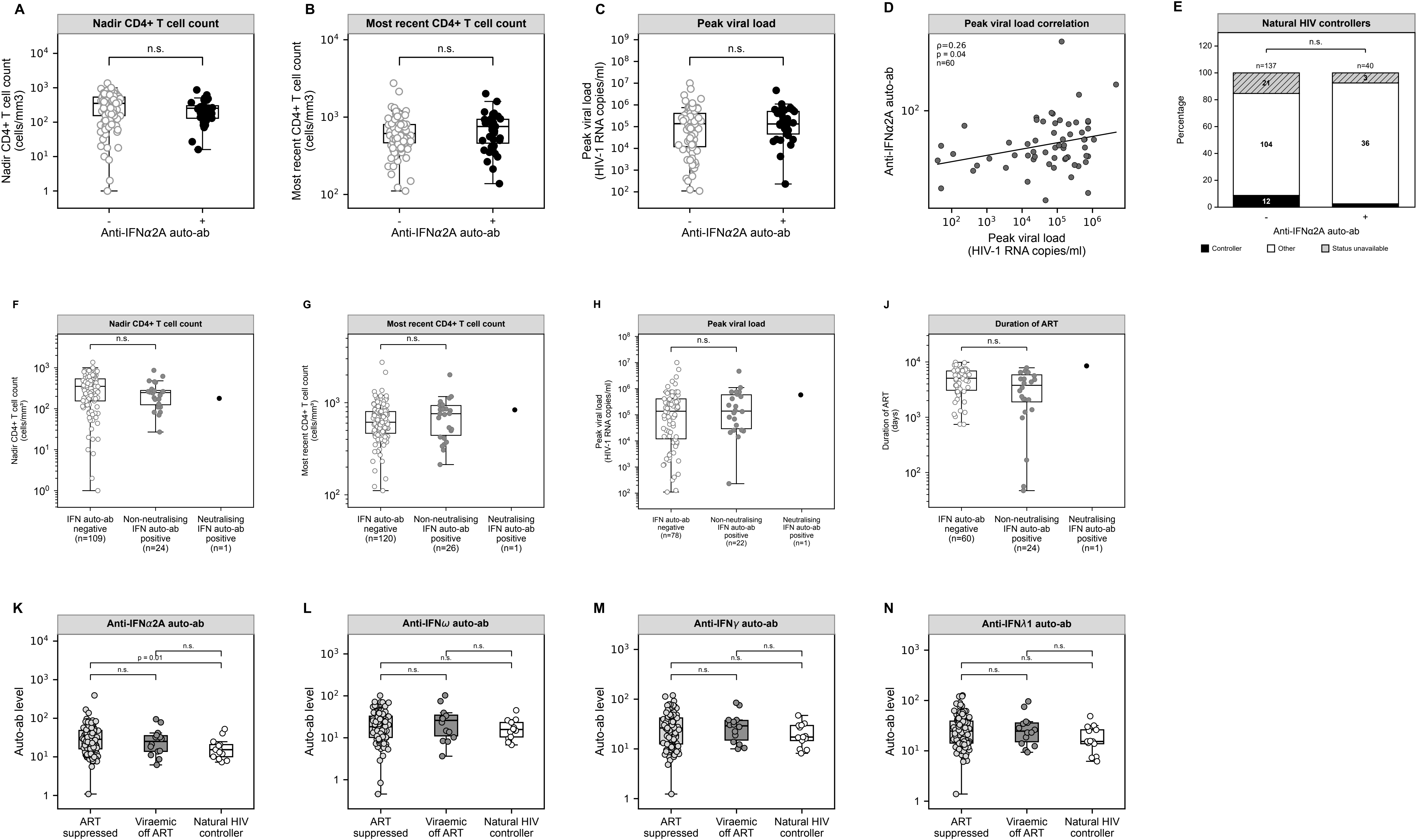
Associations between IFN autoantibodies and HIV clinical parameters in PLWH. (A–C) Nadir CD4+ T-cell count (A), most recent CD4+ T-cell count (B) and peak HIV-1 viral load (C) stratified by anti-IFNα2A binding autoantibody status. Natural HIV controllers, defined by recorded elite-controller or long-term-non-progressor status, were excluded from A–D. Peak viral-load analyses included available historical measurements >50 copies/ml, irrespective of ART status at sampling. Differences between autoantibody-negative and -positive groups were not significant (two-sided Mann–Whitney U tests). (D) Association between peak HIV-1 viral load and anti-IFNα2A autoantibody level in PLWH positive for at least one tested IFN-binding autoantibody specificity, excluding natural HIV controllers (n = 60). The fitted line represents linear regression of log10-transformed measurements; the association was assessed using Spearman’s correlation (ρ = 0.26, p = 0.04). (E) Distribution of natural HIV-controller status among anti-IFNα2A binding autoantibody-negative (n = 137) and -positive (n = 40) PLWH. The negative group included 12 controllers, 104 other participants and 21 with unavailable status; the positive group included 1 controller, 36 other participants and 3 with unavailable status. Black, white and hatched segments denote controllers, other participants and unavailable status, respectively. Numbers indicate participant counts. The controller-frequency comparison was not significant. (F–H, J) Nadir CD4+ T-cell count (F), most recent CD4+ T-cell count (G), peak HIV-1 viral load (H) and ART duration (J) in anti-IFNα2A binding autoantibody-negative, binding-positive non-neutralising and binding-positive neutralising PLWH. Neutralising activity was operationally defined as ≤15% residual IFNα reporter activity. Binding-negative participants were included irrespective of reporter-data availability; binding-positive participants required reporter data for functional classification. Twelve binding-positive participants without reporter data were excluded. Group sizes, in the order listed, were 109/24/1 (F), 120/26/1 (G), 78/22/1 (H) and 60/24/1 (J). Natural HIV controllers were excluded from F–H; peak viral-load analyses in H included only recorded peaks >50 copies/ml, as in C; J included participants on or post ART with HIV RNA ≤50 copies/ml. Missing and non-positive measurements were excluded from logarithmic plots. Two-sided Mann–Whitney U tests compared the binding-negative and binding-positive/non-neutralising groups only. Holm adjustment across these four comparisons gave adjusted p = 0.321 (F), 0.577 (G), 0.577 (H) and 0.105 (J); all comparisons were non-significant. Other p-values in this figure are nominal and unadjusted. The single neutralising participant was displayed descriptively and excluded from statistical comparisons. (K–N) Binding autoantibody levels against IFNα2A (K), IFNω (L), IFNγ (M) and IFNλ1 (N) in ART-suppressed PLWH, viraemic PLWH off ART and natural HIV controllers. Participants receiving ART with detectable viraemia were excluded. Pairwise comparisons used two-sided Mann–Whitney U tests. Anti-IFNα2A autoantibody levels were lower in natural HIV controllers than in ART-suppressed PLWH (p = 0.01); all other comparisons were not significant. Throughout, points represent individual participants, boxes indicate medians and interquartile ranges, and whiskers extend to the most extreme observations within 1.5 × IQR. The single neutralising participant in F–H and J is shown as a point. n.s., not significant; ART, antiretroviral therapy.

Correlation analyses were restricted to PLWH positive for auto-a against at least one IFN sub-type. Analyses found a weak but statistically significant positive correlation between anti-IFNα2A auto-ab level and peak HIV-1 viral load (n = 60; Spearman ρ = 0.26, p = 0.04463; Figure 4D). Anti-IFNω auto-ab level was also positively correlated with peak viral load (n = 60; ρ = 0.27, p = 0.03564), whereas anti-IFNγ and anti-IFNλ1 levels were not significantly correlated with virological outcomes. We calculated the mean anti-IFN auto-ab level as the arithmetic mean of each participant’s available auto-ab binding measurements for IFNα2A, IFNω, IFNγ and IFNλ1. This mean level also correlated positively with peak viral load (n = 60; ρ = 0.28, p = 0.03201; Supplementary Figure 2). Analyses of most recent viral load were restricted to viraemic ART-naïve participants without natural controller status; analyses of ART duration were restricted to ART-experienced participants with viral load ≤50 copies/ml (Supplementary Figure 2). The frequency of natural HIV-controller phenotypes did not differ significantly by anti-IFNα2A auto-ab status, occurring in 12/116 auto-ab-negative PLWH (10.3%) and 1/37 auto-ab-positive PLWH (2.7%; Figure 4E). ART status was unavailable for 24 participants (21 auto-ab-negative and 3 auto-ab-positive) who were excluded from this comparison.

We next compared HIV clinical parameters between anti-IFNα2A binding auto-ab-negative PLWH and binding auto-ab-positive PLWH with non-neutralising IFNα activity. Natural HIV controllers were excluded from CD4+ T cell count and peak viral-load analyses, and peak viral-load analyses included only recorded values >50 copies/ml. Nadir CD4+ T cell count (n = 109 versus 24; p = 0.107), most recent CD4+ T cell count (n = 120 versus 26; p = 0.289) and peak HIV-1 viral load (n = 78 versus 22; p = 0.405) did not differ significantly between these groups (Figure 4F–H). ART duration did not differ significantly after correction for multiple comparisons; the median was numerically lower in the auto-ab positive group (median 3,779.5 [IQR 1,895.25–5,847.0] versus 5,081.5 [3,072.75–6,873.25] days in the auto-ab-negative group; n = 24 versus 60; nominal p = 0.026; Holm-adjusted p = 0.105; Figure 4J). The single participant meeting the ≤15% IFNα neutralisation criterion is displayed descriptively and excluded from statistical comparisons. Anti-IFN auto-ab levels were compared among ART-suppressed PLWH, viraemic PLWH off ART and natural HIV controllers. Anti-IFNα2A auto-ab levels were lower in natural HIV controllers than in ART-suppressed participants (median Gyrolab fluorescence intensity 15.34 [IQR 10.09–20.76] versus 28.57 [IQR 16.16–48.35]; p = 0.01239), whereas other pairwise comparisons were not statistically significant (Figures 4K-N).

### Anti-IFN auto-ab status is not strongly associated with markers of viral co-infection

Pre-existing anti-IFN auto-abs have been associated with impaired viral control and severe disease following viral infection, including SARS-CoV-2 infection, herpesvirus disease and chronic hepatitis B (Bastard et al., 2020; Fink et al., 2025; Hill et al., 2026). Conversely, it has been proposed that cumulative infectious burden and associated immune dysregulation may contribute to the development of de novo anti-IFN auto-abs (Woodruff et al., 2022; Fernbach et al., 2024; Fournier et al., 2026). To explore whether anti-IFN auto-ab status was associated with evidence of past or current non-HIV viral co-infection, we analysed molecular and serological viral biomarkers collected as part of routine care in the PLWH cohort. Median EBV DNA and HBsAg quantities were numerically higher in anti-IFNα2A binding auto-ab-positive participants, but these differences were not statistically significant (Table 2). Anti-IFN auto-ab status was not significantly associated with other available biomarkers of hepatitis virus, herpesvirus or respiratory virus infection (Table 2).

**Table 2.** Viral biomarkers by anti-IFNα2A auto-ab status.

| **Virus** | **Biomarker** | **anti-IFNα2A auto-ab negative** | **anti-IFNα2A auto-ab positive** | **OR** | **p value** |
|---|---|---|---|---|---|
| CMV | CMV DNA | 4/23 (17.4%) | 4/17 (23.5%) | 1.46 | 0.702 |
| EBV | EBV DNA | 5/6 (83.3%) | 3/5 (60.0%) | 0.30 | 0.545 |
|  | EBV DNA quant | 2735.00 [1210.0-7835.0] | 27000.00 [14900.0-188500.0] | / | 0.233 |
| HSV | HSV DNA | 4/17 (23.5%) | 3/11 (27.3%) | 1.22 | 1.000 |
| HBV | HBsAg | 4/64 (6.2%) | 1/34 (2.9%) | 0.45 | 0.656 |
|  | HBsAg quant. | 3488.86 [1864.4-3820.2] | 4702.02 [4702.0-4702.0] | / | 0.371 |
|  | HBsAb | 60/64 (93.8%) | 28/34 (82.4%) | 0.31 | 0.091 |
|  | HBcAb | 28/64 (43.8%) | 13/33 (39.4%) | 0.84 | 0.846 |
| HCV | HCV IgG | 4/63 (6.3%) | 4/34 (11.8%) | 1.97 | 0.445 |
| Influenza | Influenza RNA | 8/33 (24.2%) | 2/21 (9.5%) | 0.33 | 0.284 |

Data are n/N (%) for qualitative variables or median [IQR] for quantitative variables. Binary comparisons used Fisher's exact or chi-square tests as indicated in the source analysis; continuous data were compared using two-sided Mann-Whitney U tests. Influenza RNA was detected by nasopharyngeal swab PCR. HBsAg is reported as detectable antigen; CMV DNA, EBV DNA, and HSV DNA variables are qualitative measures of detectable herpesvirus DNA. OR, odds ratio; IFN, interferon; auto-ab, auto-antibody.

We also assessed SARS-CoV-2 outcomes among participants enrolled in a sub-study of PLWH with suspected or confirmed infection. Anti-IFNα2A auto-ab status was not significantly associated with symptomatic COVID-19 or long COVID (Table 3). Among anti-IFNα2A auto-ab-positive participants with recorded SARS-CoV-2 infection, no severe or critical cases were documented, although disease severity was not recorded for most cases. No cases of *Mycobacterium tuberculosis* or invasive fungal disease were identified in the PLWH cohort so it was not possible to assess associations between anti-IFNγ auto-abs and these outcomes, which have been described in non-HIV settings, including mycobacterial disease associated with neutralising anti-IFNγ auto-abs (Lin et al., 2016).

**Table 3.** SARS-CoV-2 outcomes by anti-IFNα2A auto-ab status.

| **Outcomes** | **anti-IFNα2A auto-ab negative<br>(n=71)** | **anti-IFNα2A auto-ab positive<br>(n=5)** | **p value** |
|---|---|---|---|
| Symptomatic COVID-19 | 40/71 (56.3%) | 1/5 (20.0%) | 0.174 |
| Long COVID | 19/71 (26.8%) | 1/5 (20.0%) | 1.000 |

Data are n/N (%). Denominators combine suspected and confirmed SARS-CoV-2 infection groups. Symptoms were counted as mild, moderate, severe, or critical disease severity; asymptomatic cases were counted as not symptomatic. Long COVID was counted from positive long\_covid19\_status. Comparisons used Fisher exact tests. IFN, interferon; auto-ab, auto-antibody.

## Discussion

In this study, binding auto-abs against type I, II and III IFNs were enriched in PLWH compared to HIV-negative controls. The association between HIV status and auto-ab remained after adjustment for age group, sex, ethnicity and sampling year. We detected a weak positive association between anti-IFNα, anti-IFNω and mean anti-IFN auto-ab levels and historical peak HIV-1 viral load consistent with impaired anti-viral control *in vivo*. Median EBV DNA and HBsAg quantities were numerically higher in binding auto-ab-positive PLWH, but neither comparison was statistically significant. Given the small sample size and non-significant associations, these findings should be interpreted cautiously but warrant investigation in larger cohorts to determine whether anti-IFN auto-abs are associated with altered viral control. Despite the relationship between clinical parameters and auto-ab, only one auto-ab positive PLWH demonstrated serum IFN neutralisation *in vitro* (1/28, 3.6% of auto-ab positive PLWH tested for serum IFN neutralisation activity). Our study also found no overt evidence of serum polyreactivity in auto-ab positive PLWH and no association with common cellular autoimmune immunophenotypes.

Previous studies reported neutralising anti-T1IFN auto-ab in 0.82% and approximately 1.9% of PLWH, respectively (Jensen et al., 2026; Fernbach et al., 2024). Direct comparison with our findings is limited by differences in the IFN subtypes tested, neutralisation thresholds and the denominator populations tested for functional serum neutralisation. Our estimate of binding anti-T1IFN auto-ab is higher but comparable to the single study reporting 11.6% prevalence of binding anti-IFNα2A and/or anti-IFNω auto-ab in a younger less ethnically diverse PLWH population (Imberti et al., 2023). Our study is the first to measure anti-T2 and T3IFN auto-abs in PLWH, with significantly higher prevalence detected compared to HIV-negative participants. Unlike for anti-T1IFN auto-abs, no participant met the criterion for serum T2IFN neutralisation *in vitro* and no association was found between anti-T2IFN or T3IFN auto-abs and clinical parameters tested. Large population studies highlight the distinction between binding and neutralising anti-IFN auto-abs. Peel et al. (2024) detected anti-IFNγ binding auto-abs in 49.2% of 8430 healthy individuals, without detectable serum T2IFN neutralisation activity. Although both studies used Gyros-based binding assays, positivity thresholds were defined differently with Peel et al. using positive-control-based thresholds, whereas we used thresholds derived from a relatively small HIV-negative control population. These methodological differences limit direct comparison of prevalence estimates. Together with our finding of no detectable strong IFNγ inhibition in tested PLWH, these observations emphasise that binding anti-IFNγ auto-abs alone should not be interpreted as evidence of impaired IFNγ function. (Peel et al., 2024). Our estimates for binding anti-IFNλ auto-ab are comparable to available estimates in the general population were serum T3IFN neutralisation activity has also not been demonstrated (Vanker et al., 2023).

The immunopathogenesis of anti-IFN auto-ab remains uncertain. In the general population, anti-T1IFN auto-abs are associated with increasing age (Bastard et al., 2021). In PLWH, development of anti-T1IFN auto-ab has been linked to concurrent loss of peripheral immune tolerance measured by preceding anti-nuclear antibody in longitudinal samples (Fernbach et al., 2024). In analyses of patients with anti-T1IFN auto-ab who developed severe COVID, type I IFN-specific memory B cells pre-date SARS-CoV-2 infection and demonstrate significant clonal diversity akin to patients with monogenic disorders of immune tolerance (Fournier et al., 2026). While these data indirectly implicate autoreactive T cells this has not been investigated *in vivo*. We hypothesised that broad T cell dysfunction associated with chronic viral infection such as HIV infection may mimic this state. We did find that median nadir CD4+ T cell counts in PLWH with detectable anti-IFN auto-ab were lower than for individuals without auto-ab although this did not reach statistical significance. In the subgroup of PLWH with available PBMC for cellular immunophenotyping, we found no differences in frequency of B or T cells subsets associated with autoimmunity including atypical B cells and T follicular helper cells. Cloned anti-T1IFN auto-ab from patients with severe COVID have demonstrated cross-reactivity across IFNα/ω subtypes (Fournier et al., 2026). This differs from polyreactivity to unrelated antigens, for which we found no increase in sera from anti-T1IFN auto-ab-positive participants in our study population. Our findings do not contradict published mechanistic studies and importantly our study was not designed to identify significant differences in immunophenotypes between auto-ab negative and positive groups. Further, it remains unknown whether immunopathological mechanisms are shared between individuals with rare neutralising anti-T1IFN auto-ab and more common non-neutralising anti-T1IFN, T2IFN and T3IFN auto-abs. PLWH experience overlapping features of chronic immune activation, altered B cell selection, and persistent inflammatory stimulation. In this context, anti-IFN auto-abs may be clinically relevant either as mediators of impaired antiviral cytokine signalling or as biomarkers of broader immune dysregulation. The finding that anti-IFNα auto-ab levels were lower in natural HIV controllers may reflect better preserved immune function, and less immune dysregulation, in this population. However the sub-population tested was small and no differences were found between controllers for auto-ab against other IFN subtypes.

Our study has several limitations. The study was an observational cross-sectional analysis, which limits inference about onset and duration of IFN autoreactivity. Our study was likely under-powered to report associations between relatively rare neutralising anti-IFN auto-ab and outcomes, including virological biomarkers and immunophenotypes. However, our study provides preliminary analyses that support design of larger prospective studies in populations of PLWH. As for all other available studies in this field, analyses are only available from low HIV prevalence settings (Europe and North America) and there is an urgent need for representative studies of anti-IFN auto-ab in more diverse populations globally. Development of anti-IFN auto-abs has been associated with exogenous T1IFN in CHB patients (Fink et al., 2025). It is possible that study participants with detectable anti-T1IFN auto-ab may have previously received therapeutic T1IFN therapy early in the HIV pandemic, however treatment-induced anti-IFNα auto-ab seroreverted within 12 months in seven individuals in the CHB study, although persistence was observed in another individual (Fink et al., 2025) and any unrecorded exposure to IFN therapy in our study population is likely to be more than 20 years distant from the time of sampling for this study. Detection of neutralising anti-type I IFN auto-abs depends on the IFN concentration used in reporter assays (Bastard et al., 2021). The observed reduction in serum reporter activity does not establish antibody-mediated inhibition. Without confirmatory IgG-depletion or purified-IgG experiments, contributions from other serum factors cannot be excluded. Detailed characterisation of auto-ab effector function in this population will require B cell sequencing and auto-ab cloning, which was beyond the scope of this work.

Anti-IFN auto-ab may represent a feature of immune dysregulation in PLWH and place HIV alongside other chronic or severe viral settings in which IFN autoreactivity may be biologically relevant. However, despite binding anti-IFN auto-abs being enriched in PLWH, auto-ab T1IFN neutralisation activity was rare and T2IFN neutralisation absent. Given the apparent high prevalence of non-neutralising anti-T2 and anti-T3IFN auto-ab in the general population it is difficult to ascribe clinical significance to detection of these auto-ab. Further studies are required to characterise the significance of these auto-ab in health and disease. The relationship between neutralising anti-T1IFN auto-ab and clinical outcomes remains uncertain and further characterisation will require larger longitudinal multi-site studies to establish timing, stability, aetiology and clinical consequences of these auto-ab in PLWH and HIV-negative populations to provide broader understanding of this emerging form of autoimmunity.

## Materials and methods

### Study participants and clinical data

Peripheral blood mononuclear cell (PBMC) and serum samples were obtained from HIV-negative control participants recruited through the Institute of Immunity and Transplantation at University College London (UCL; n = 44), the Ian Charleson Day Centre (ICDC) at the Royal Free London NHS Foundation Trust (n = 50), and Mortimer Market Centre (MMC; n = 25). Samples from PLWH were obtained through ICDC (n = 100) and Mortimer Market Centre (n = 77). Serum samples from individuals with systemic lupus erythematosus (SLE) attending the University College London Hospital (UCLH) rheumatology clinic were included as a disease control group. All participants provided written informed consent. Samples and clinical data were collected under local research ethics approval including London Hampstead Research Ethics Committee for ICDC participants (14/LO/1409), Research Ethics Committee (REC) Berkshire (REC 16/SC/0265) and South Central - Hampshire B (REC 19/SC/0423), with both approvals covering UCL and MMC participants and UCLH Health Service ethical committee, under REC reference no. 14/SC/1200 for participant with SLE. Recorded serum collection dates spanned November 2015 to December 2023. ICDC PLWH samples (n = 100) collected December 2015–November 2016; HIV-negative controls (n = 50) collected November 2015–November 2016. At MMC, collection dates were available for 33/77 PLWH (June–November 2020) and all 25 HIV-negative controls (July 2020–February 2023), after pandemic onset. All 44 UCL HIV-negative controls were collected between January-December 2023. Collection dates were unavailable for 44/77 MMC PLWH and all 20 SLE comparators. Demographic, clinical and laboratory variables were abstracted from electronic medical records. Participants living with HIV were classified as elite controllers if they maintained undetectable HIV-1 viral load without ART for more than 5 years. Participants living with HIV were classified as long-term non-progressors if they maintained CD4 T cell counts above 500 copies/mm^3^ with detectable HIV-1 viral load without ART for more than 5 years. Sample storage and data handling were performed in accordance with applicable data protection requirements.

### Cell culture

Type I IFN signalling was assessed using a HEK293 reporter cell line carrying a firefly luciferase reporter under the control of an interferon-stimulated response element (ISRE) promoter in the pGL4.45 backbone, as previously described. Type II IFN signalling was assessed using a commercial HEK-Dual IFNγ reporter cell line stably transfected with STAT1 and reporter genes encoding secreted embryonic alkaline phosphatase and Lucia/Gaussia luciferase under the control of a γ-activated sequence (GAS) promoter. Cells were thawed, expanded and maintained in Dulbecco’s modified Eagle medium (DMEM) supplemented with 10% fetal bovine serum and 1% penicillin-streptomycin. Cells were cultured to approximately 1e6 cells/ml and maintained at 2e5 cells/ml (37°C, 5% CO2) before use in reporter assays.

### Type I and type II IFN neutralisation bioassay

We used HEK293 cells stably transfected with sub-type pathway-specific genes, as described above, to assess the effect of patient serum on activation of T1 and T2 IFN responses. HEK293 reporter cells were re-suspended in antibiotic-free DMEM containing 10% FBS and seeded at a density of 2e5 cells/ml in 96-well photometric flat-bottomed microplates, then placed in the incubator (37°C, 5% CO2, 4 hours). Neat participant serum was heat-inactivated (56°C, 30 minutes) before being added to wells with a final dilution of 1:10 in three physiologically relevant conditions: media only (No IFN), low dose IFN (0.1ng/ml IFNα or 0.25ng/ml IFNγ), and high dose IFN (10ng/ml IFNα or 0.75ng/ml IFNγ). HEK293 cell-only and respective anti-IFN monoclonal antibody conditions were used as controls. Sifalimumab (100 ng/ml) was recorded as the anti-IFNα monoclonal antibody control. At 0.1 ng/ml IFNα, its median residual signalling across 12 plate-level control records was 80.3% (range 53.8–109.5%), calculated for each plate as 100 × control luminescence divided by the mean luminescence of the four same-plate IFN-stimulated cell-only control wells. This recorded control result was not used to classify serum neutralising activity. Plates were left in the incubator (37°C, 5% CO2, 16 hours) prior to luminescence detection. All media was removed from wells containing T1 HEK293 ISRE reporter cells, which were subsequently lysed using a cell lysis buffer (pH 7.8) made in house (room temperature, 20mins) prior to addition of oxyluciferin detection reagent. Supernatant was instead carefully pipetted from wells containing T2 HEK293 GAS reporter cells into fresh 96-well photometric flat-bottomed microplates and oxyluciferin detection reagent added. Luciferase detection reagents were added immediately prior to analysis on the luminometer in all experiments. Luminescence detection (BioTek Synergy H1 Multimode Reader, Agilent Technologies) of either Firefly or Lucia/Gaussia luciferase levels correlate directly with activation of the relevant promoter sequence, as described above, which acts a direct surrogate measure of IFN signalling. Results have been presented as fold change, expressed as a percentage, of our HEK293 cell-only negative control for T1 IFN reporter and anti-IFNγ monoclonal antibody for T2 IFN reporter. For the analyses shown in Figure 2, neutralising activity was operationally defined as ≤15% residual signalling for both IFNα and IFNγ. The fixed threshold was applied consistently across participant groups and used for exploratory classification. Historical SLE samples were selected separately for each pathway: three samples with high anti-IFNα binding levels for IFNα and the three lowest low-dose IFNγ activities among 20 SLE samples for IFNγ. These separately assayed samples were excluded from HIV-negative versus PLWH comparisons.

### Anti-IFN autoantibody detection by Gyrolab immunoassay

The method used here has been previously developed by Bastard et al. Serum samples were prepared by diluting neat 1:10 in 1X phosphate-buffered saline (PBS) with 0.01% Tween-20 (PBS-T) and again 1:10 in REXXIP H in 96-well microplates for storage at -20°C. IFNα2A and IFNω (T1 IFNs), IFNγ (T2 IFN), and IFNλ1 (T3 IFN), selected as representative capture cytokines. Each were biotinylated at a biotin-to-protein molar ratio of 1:4 using the EZ-Link™ Sulfo-NHS-Biotinylation Kit (Thermo Scientific), according to manufacturer’s instructions. Protein concentration was determined using the NanoDrop™ Lite Spectrophotometer (Thermo Scientific) and diluted to an appropriate concentration prior to plating. Goat anti-human IgG labelled with AlexaFluor-647 was selected as the detect reagent and was diluted at a 1:500 ratio in REXXIP F. The required volumes of serum samples, wash, capture and detect reagents, pre-defined by Gyrolab Manager Software, were transferred to 96-well PCR plates to be placed in the Gyrolab XPlore machine with a 1000 high-binding capacity (HC) Bioaffy compact disc (CD). Wash buffer pH11 was diluted in 1L distilled H2O. Data generated were exported and semi-quantitative arbitrary 1% PMT values were normalised against results from HIV negative controls, from the Institute of Immunity and Transplantation at University College London in North London, to account for variations between runs. Threshold for detectable anti-IFN auto-antibody against each subtype tested was calculated as 2 standard deviations above the mean of HIV negative control values. Cleaning cycles were performed in 20% ethanol. Reagents and consumables used for Gyrolab assays are listed in Supplementary Table 2.

### B cell phenotyping by flow cytometry

Cryopreserved PBMCs were thawed into pre-warmed complete RPMI containing 10% fetal bovine serum, centrifuged, counted by trypan blue exclusion, rested for 30 min at 37°C and stained in 96 well plates. Cells were stained with fixable Blue Live/Dead dye followed by surface antibodies against CD19, CD20, CD3, CD14, CD38, IgD, CD21, CD27, IgG and IgM. Cells were washed, fixed with BD Cytofix, resuspended in FACS buffer, filtered through cell-strainer tubes and acquired by flow cytometry. Compensation was performed using single-stained compensation beads. Unstained, Live/Dead-only and fluorescence-minus-one controls were included to support gating. Total PBMCs were gated to identify lymphocytes by forward and side scatter, followed by singlet discrimination using FSC-H and FSC-A. Live cells were identified using Blue Live/Dead UV staining. B cells were gated as CD19+ cells with exclusion of CD3/CD14+ events. Plasmablasts were defined as CD20low CD38high and non-plasmablast B cells as CD20+ CD38low/negative. IgD was used to exclude naive B cells before analysis of class-switched memory B cells. CD21 and CD27 expression defined activated memory B cells (CD21- CD27+), resting memory B cells (CD21+ CD27+), intermediate memory B cells (CD21+ CD27-) and atypical memory B cells (CD21- CD27-).

The antibody panel used for B-cell phenotyping is listed in Supplementary Table 3.

Note. PBMCs were stained with a fixable viability dye followed by surface antibodies for B cell phenotyping. CD3 and CD14 were combined in the BV510 channel and used as exclusion markers. Dilutions are shown as final staining dilution

### T cell phenotyping by flow cytometry

T cell phenotyping used the same PBMC preparation, staining, fixation and acquisition workflow, with a distinct gating strategy. PBMCs were gated on FSC-A and SSC-A to identify lymphocytes, followed by singlet discrimination using FSC-A and FSC-H. Live lymphocytes were selected as fixable viability dye-low/negative CD14- cells. Cells were separated into CD3+ T cells and CD3- non-T cells. Within the CD3− population, NK cells and B cells were identified as CD56+ and CD19+ cells, respectively, and reported as a percentage of total live lymphocytes. CD3+ T cells were subdivided into CD4+ and CD8+ populations. Within both CD4+ and CD8+ T cells, memory differentiation subsets were defined by CD45RA and CCR7 expression as naive (CD45RA+ CCR7+), central memory (CD45RA- CCR7+), effector memory (CD45RA- CCR7-) and TEMRA (CD45RA+ CCR7-) cells. CD4+ and CD8+ T cells were also assessed for PD-1 and CD38 expression. CD4+ T cells were stratified by CXCR5 expression. CXCR5+ CD4+ T cells were classified as circulating T follicular helper cells and CXCR5- CD4+ T cells as non-T follicular helper CD4+ T cells. Within these populations, CD25+ CD127- cells were identified as T follicular regulatory cells or regulatory T cells, respectively. Non-T follicular regulatory CXCR5+ CD4+ T cells were assessed for activated T follicular helper phenotype, defined as PD-1+ CXCR3-.

The antibody panel used for T-cell phenotyping is listed in Supplementary Table 4.

Note. Cryopreserved PBMCs were thawed and rested for 30 min at 37°C in R-20 medium prior to staining. Chemokine receptor staining for CXCR5, CCR7 and CXCR3 was performed at 37°C, followed by staining with the remaining surface antibody panel and viability dye at 4°C. Cells were fixed with BD Cytofix prior to acquisition. Samples were acquired on a BD Biosciences LSRFortessa calibrated using Rainbow beads.

### Serum antibody polyreactivity ELISA

Serum antibody polyreactivity was assessed by ELISA using five antigens: Salmonella enterica serovar Typhimurium flagellin, calf thymus double-stranded DNA, human insulin, Escherichia coli lipopolysaccharide and bovine cardiolipin. Half-area 96 well plates were coated overnight with 25 microliters per well of antigen solution. Flagellin was coated at 2 ug/mL, double-stranded DNA at 10 micrograms/mL, insulin at 5 micrograms/mL and lipopolysaccharide at 10 ug/mL in PBS at room temperature. Cardiolipin was coated at 10 ug/mL in 99% ethanol and air-dried overnight at 4°C. Plates were washed with double-distilled water and blocked for 1 h with PBS containing 0.05% Tween and 1 mM EDTA. Serum samples were diluted in PBS, added to antigen-coated plates in duplicate and incubated for 2 h at room temperature. Blank wells and control antibodies were included on each plate. Plates were washed and incubated for 1 h at room temperature with horseradish peroxidase-conjugated anti-human IgG diluted 1:3000 in PBS/Tween/EDTA buffer. TMB substrate was added at 25 microliters per well, colour development was monitored at 650 nm, the reaction was stopped with 25 ul per well stop solution, and absorbance was measured at 450 nm. Blank absorbance values were subtracted and duplicate readings were averaged for each antigen.

## Statistical analysis

Statistical analyses were performed in Python using pandas, SciPy and statsmodels. Continuous non-parametric variables were compared between two independent groups using the Mann-Whitney U test. For comparisons across more than two independent groups, the Kruskal-Wallis test was used, followed by pairwise Mann-Whitney U tests. Categorical variables were compared using Fisher’s exact test or the chi-square test. Correlations between continuous or ordinal variables were assessed using Spearman’s rank correlation. Logistic regression was used for selected univariable and multivariable analyses, with results reported as odds ratios and 95% confidence intervals. The p values displayed for figure comparisons and correlations are nominal and unadjusted, except for Figure 4F–H and J, for which the four pairwise p-values were adjusted together using the Holm method. Statistical interpretation of these four comparisons used the adjusted p-values. These analyses were exploratory. Data are shown as median values with interquartile range or number and percentage. Statistical significance was defined as p < 0.05. *p < 0.05, **p < 0.01, ***p < 0.001 and ****p < 0.0001. The multivariable logistic regression model for type I IFN binding auto-ab positivity included age group (>65 versus ≤65 years), sex, ethnicity, HIV status and continuous sampling year, and was restricted to 235 participants with complete covariate and collection-year data. For Figure 4F–H and J, two-sided Mann–Whitney U tests compared anti-IFNα2A binding-negative participants with binding-positive participants showing non-neutralising IFNα activity. Asymptotic p-values were calculated with tie and continuity correction. The single neutralising participant was shown descriptively and excluded from these tests. Natural HIV controllers were excluded from F–H, and recorded peak viral loads had to exceed 50 copies/ml in H, as in C. Panel J included participants on or post ART with HIV RNA ≤50 copies/ml. Binding-negative participants did not require reporter data; binding-positive participants required reporter data and were classified as neutralising at ≤15% residual IFNα activity or non-neutralising at >15%. Missing and non-positive clinical measurements were excluded from logarithmic plots. Where shown, error bars around means represent SEM and horizontal summary lines indicate medians, as specified in the figure legends.

## Data availability

All data needed to evaluate the conclusions in the paper are present in the paper or the supplementary materials.

## Acknowledgments

We thank all the study participants for their time and generosity, and the clinical, nursing and research staff for their help with recruitment and sample collection. This study was supported by a British HIV Association Research Award (BHIVA/5020/2022).

## Author contributions

DF conceptualised, designed and led the study, and supervised laboratory experiments and analysis. SL performed Gyrolab immunoassays, IFN neutralisation assays and flow cytometry experiments, analysed the data and drafted the manuscript. OP and SG performed Gyrolab immunoassays and IFN neutralisation assays, and performed data analysis. CR performed the polyreactivity ELISAs. KDC, HB and CM recruited participants and supported analyses. JB, ML, LEM and DP recruited participants, co-designed the study, and reviewed analyses. All authors contributed to the final manuscript.

