## Supplementary Figures 1-4 and Supplementary Tables 1-4 for "Binding anti-interferon auto-antibodies are common in people living with HIV on effective anti-retroviral therapy but do not associate with HIV-related outcomes or autoimmunity"

#### Supplementary figure legends

Supplementary Figure 1. Workflows for IFN-binding autoantibody and functional reporter assays. (A) Schematic of the Gyrolab assay for detecting serum IFN-binding autoantibodies. Diluted serum and capture, detection and wash reagents were loaded into the Gyrolab xPlore platform. IFN-binding autoantibodies were detected using fluorescently labelled anti-human IgG. (B) Schematic of the IFN signalling reporter assay. HEK293 reporter cells were incubated with participant serum or a positive-control anti-IFN antibody and stimulated with recombinant IFN. Following incubation, cell lysates or supernatants were collected, luciferase substrate was added, and luminescence was measured.

Supplementary Figure 2. Associations between IFN-binding autoantibody levels and HIV clinical parameters in autoantibody-positive PLWH. Rows show binding autoantibody levels against IFNα2A, IFNω, IFNγ and IFNλ1, followed by the participant-level mean across available measurements for these four specificities. Columns show nadir CD4+ T-cell count, most recent CD4+ T-cell count, peak HIV-1 viral load, most recent HIV-1 viral load and ART duration. Analyses included PLWH positive for at least one IFN-binding autoantibody specificity with available paired, positive-valued measurements. Natural HIV controllers were excluded from CD4+ T-cell count and viral-load analyses. Historical peak viral-load analyses included participants irrespective of ART status at sampling; most recent viral-load analyses were restricted to viraemic, ART-naive participants. ART-duration analyses included ART-suppressed PLWH. Each point represents an individual participant, and fitted lines indicate linear regression of log10-transformed measurements. Associations were assessed using Spearman’s correlation; $\rho$, significance and sample size are indicated in each panel. Peak viral load was positively associated with anti-IFNα2A levels ($\rho = 0.26$, $p = 0.04$), anti-IFNω levels ($\rho = 0.27$, $p = 0.04$) and mean IFN autoantibody levels ($\rho = 0.28$, $p = 0.03$). n.s., not significant; ART, antiretroviral therapy.

Supplementary Figure 3. Gating strategy for B-cell phenotyping. Representative flow cytometry plots show sequential identification of lymphocytes by FSC-A and SSC-A, singlets by FSC-A and FSC-H, and viable cells by exclusion of fixable Blue Live/Dead dye-positive events. B cells were identified as CD19+ cells following exclusion of CD3/CD14+ events, with CD3 and CD14 detected in a shared BV510 exclusion channel. Within CD19+ B cells, plasmablasts were defined as CD20^low CD38^high and non-plasmablast B cells as CD20+ CD38^low/negative. IgD-negative non-plasmablast B cells were subdivided into activated memory (CD21− CD27+), resting memory (CD21+ CD27+), intermediate memory (CD21+ CD27−) and atypical memory (CD21− CD27−) populations. Arrows indicate the gating sequence; percentages indicate the frequencies within the displayed gates or quadrants. Compensation used single-stained beads, and gating was supported by unstained, viability-dye-only and fluorescence-minus-one controls.

Supplementary Figure 4. Gating strategy for T cell phenotyping. Representative flow-cytometry plots show sequential identification of lymphocytes by FSC-A and SSC-A, singlets by FSC-A and FSC-H, and viable lymphocytes as viability-dye-low/negative CD14− cells. Viable lymphocytes were separated into CD3+ T cells and CD3− non-T cells. Within the CD3− population, NK cells and B cells were identified by CD56 and CD19 expression, respectively, and their frequencies were expressed relative to total viable lymphocytes. CD3+ T cells were subdivided into CD4+ and CD8+ populations. Circulating T follicular helper (Tfh) cells were defined as CXCR5+ CD4+ T cells. CD25+ CD127− cells within the CXCR5+ and CXCR5− CD4+ populations were designated T follicular regulatory (Tfr) cells and regulatory T cells (Treg), respectively. Non-Tfr cells comprised CXCR5+ CD4+ T cells excluding the Tfr gate. PD-1 expression was assessed within CD4+ and CD8+ T cell populations. Arrows indicate the gating sequence; percentages indicate the frequencies within the displayed gates.

#### Supplementary Table 1. Characteristics of the PLWH participant meeting the IFNα neutralisation criterion

| **Demographic and HIV clinical characteristics** | **PLWH168 (n = 1)** |
| --- | --- |
| Age at sampling, years | 56 |
| Sex | Male |
| Ethnicity | Caucasian |
| ART status at sampling | On ART |
| Natural HIV-controller classification | NA |
| ART duration, years | 23 |
| Current CD4+ T-cell count, cells/$mm^3$ | 836 |
| Nadir CD4+ T-cell count, cells/$mm^3$ | 179 |
| CD4:CD8 ratio | NA |
| Current HIV-1 RNA, copies/ml | 40 |
| Peak HIV-1 RNA, copies/ml | 578,000 |
| **IFN autoantibodies and signalling** | |
| Anti-IFNα2A binding level | 56.50 (positive) |
| Anti-IFNω binding level | 41.62 (positive) |
| Anti-IFNγ binding level | 46.57 (positive) |
| Anti-IFNλ1 binding level | 44.40 (positive) |
| Residual IFNα activity at 0.1 ng/ml IFNα | 14.84% |
| Meets ≤15% residual IFNα activity criterion | Yes |
| Meets ≤15% residual IFNγ activity criterion | No |
| **Viral biomarkers** | |
| CMV DNA in blood | Not detected |
| EBV DNA in blood | Detected |
| EBV DNA quantity, IU/ml | 350,000 |
| HBsAg | Negative |
| HBsAg quantity | NA |
| Anti-HBs | Positive |
| Anti-HBc | Positive |
| HCV IgG | Negative |
| Positive respiratory virus testing | No |

| **Demographic and HIV clinical characteristics** | **PLWH168 (n = 1)** |
| --- | --- |
| **SARS-CoV-2 outcomes** | |
| Symptomatic COVID-19 | NA |
| Long COVID | NA |

Values are individual observations. NA, not available. Neutralisation criterion: ≤15% residual IFNα signalling. Binding levels are Gyrolab assay values. ART, antiretroviral therapy.

#### Supplementary Table 2. Reagents and consumables used for Gyrolab binding assays

| Reagent | Manufacturer | Catalogue number |
| --- | --- | --- |
| Recombinant human IFNα2A | Miltenyi BioTec | 130-093-874 |
| Recombinant human IFNω | Merck KGaA | SR-P3061 |
| Recombinant human IFNγ | Merck KGaA | IF002 |
| Recombinant human IFNλ1 | Thermo Fisher Scientific | 300-02L |
| REXXIP H | Gyrolab Technologies | P0004822 |
| REXXIP F | Gyrolab Technologies | P0004825 |
| Wash buffer pH 11 | Gyrolab Technologies | P0020096 |
| EZ-Link™ Sulfo-NHS-Biotinylation Kit | Thermo Fisher Scientific | A39257 |
| Goat anti-human IgG (Alexa Fluor 647) | Thermo Fisher Scientific | A21445 |
| 96-well microplates | Corning Costar | 7007 |
| 96-well PCR plates | Gyrolab Technologies | P0004861 |
| 1000 HC Bioaffy CD | Gyrolab Technologies | P0020245 |

IFN, interferon; CD, compact disc; HC, high capacity.

#### Supplementary Table 3. Antibody panel used for B-cell phenotyping by flow cytometry

| Marker | Fluorophore | Supplier and catalogue number | Dilution |
| --- | --- | --- | --- |
| IgG | FITC | BD Biosciences #560952 | 1:20 |
| Live/Dead viability dye | UV | Invitrogen #L23105 | 1:500 |
| CD19 | BV786 | BD Biosciences #740968 | 1:50 |
| CD27 | BUV395 | BD Biosciences #563815 | 1:100 |
| IgD | PE-Cy7 | BD Biosciences #561314 | 1:100 |
| IgM | APC-Cy7 | BioLegend #314520 | 1:100 |
| CD20 | Alexa Fluor 700 | BD Biosciences #560631 | 1:100 |
| CD21 | BV711 | BD Biosciences #563163 | 1:100 |
| CD38 | PE-Dazzle | BD Biosciences #562288 | 1:200 |
| CD3 | BV510 | BioLegend #317332 | 1:200 |
| CD14 | BV510 | BioLegend #301842 | 1:200 |

PBMCs were stained with a fixable viability dye followed by surface antibodies for B-cell phenotyping. CD3 and CD14 were combined in the BV510 channel and used as exclusion markers. Dilutions indicate final staining dilutions. PBMCs, peripheral blood mononuclear cells.

### Supplementary Table 4. Antibody panel used for T-cell phenotyping by flow cytometry

| Marker | Fluorophore | Clone | Supplier | Staining temperature |
| --- | --- | --- | --- | --- |
| CXCR5 | BB515 | RF8B2 | BD Biosciences | 37°C |
| CCR7 | APC/Cy7 | G043H7 | BioLegend | 37°C |
| CXCR3 | PE/Cy5 | 1C6/CXCR3 | BD Biosciences | 37°C |
| CD3 | PerCP/eFluor 710 | SK7 | Thermo Fisher | 4°C |
| CD4 | PE/Dazzle 594 | RPA-T4 | BioLegend | 4°C |
| CD8 | BV711 | RPA-T8 | BioLegend | 4°C |
| CD14 | BV510 | M5E2 | BioLegend | 4°C |
| CD19 | APC | HIB19 | BioLegend | 4°C |
| CD25 | PE/Cy7 | 2A3 | BD Biosciences | 4°C |
| CD38 | BV785 | HIT2 | BioLegend | 4°C |
| CD45RA | Alexa Fluor 700 | HI100 | BioLegend | 4°C |
| CD56 | BV605 | NCAM16.2 | BD Biosciences | 4°C |
| CD127 | BV650 | A019D5 | BioLegend | 4°C |
| PD-1 | BV421 | EH12.2H7 | BioLegend | 4°C |
| Live/Dead viability dye | Aqua | NA | Thermo Fisher | 4°C |

Cryopreserved PBMCs were thawed and rested for 30 min at 37°C in R-20 medium before staining. CXCR5, CCR7 and CXCR3 were stained at 37°C, followed by the remaining surface antibodies and viability dye at 4°C. Cells were fixed with BD Cytofix and acquired on a BD Biosciences LSRFortessa calibrated using Rainbow beads. NA, not applicable for the viability-dye clone; PBMCs, peripheral blood mononuclear cells.

### Supplementary Figure 1

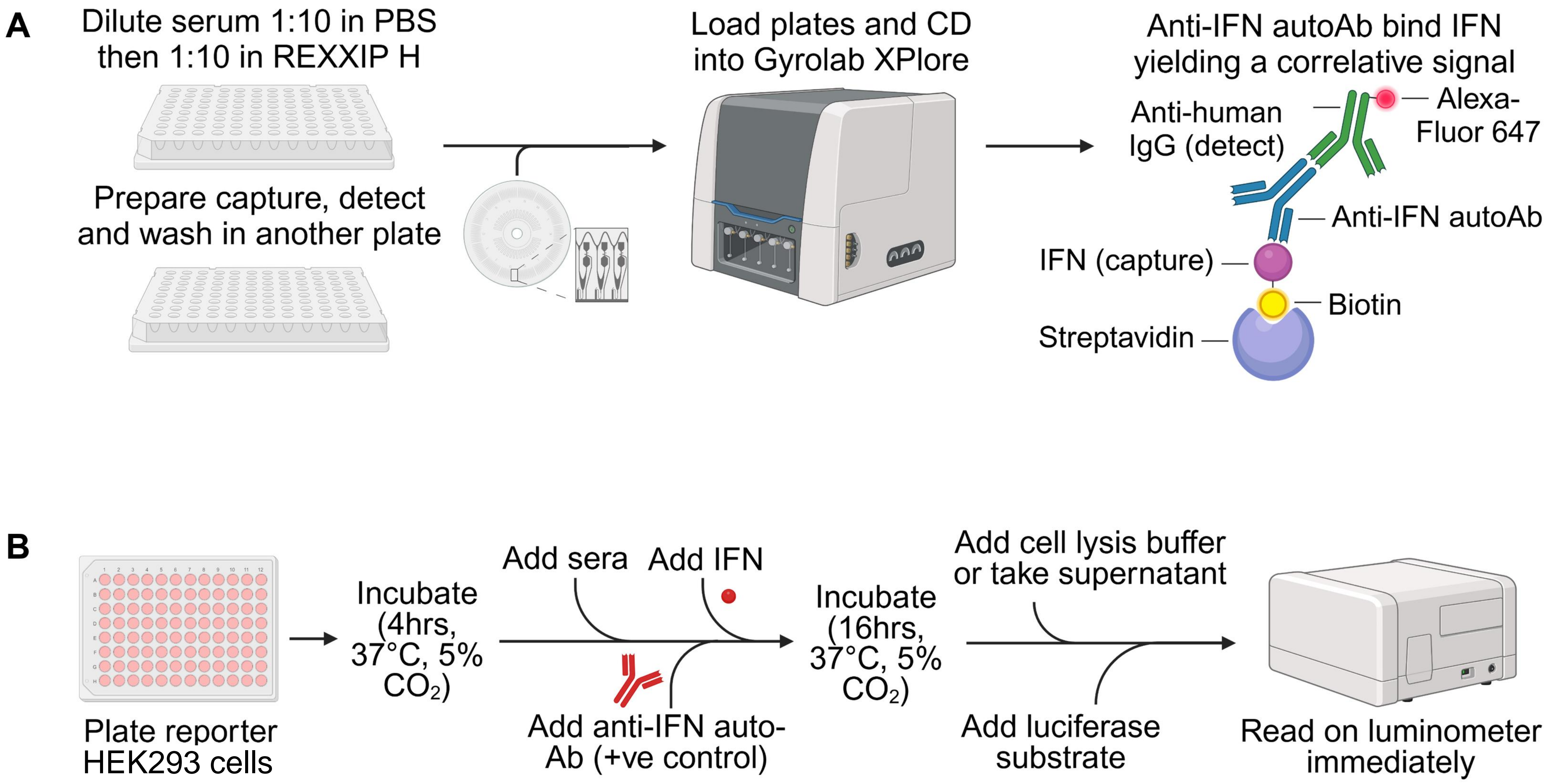

### Supplementary Figure 2

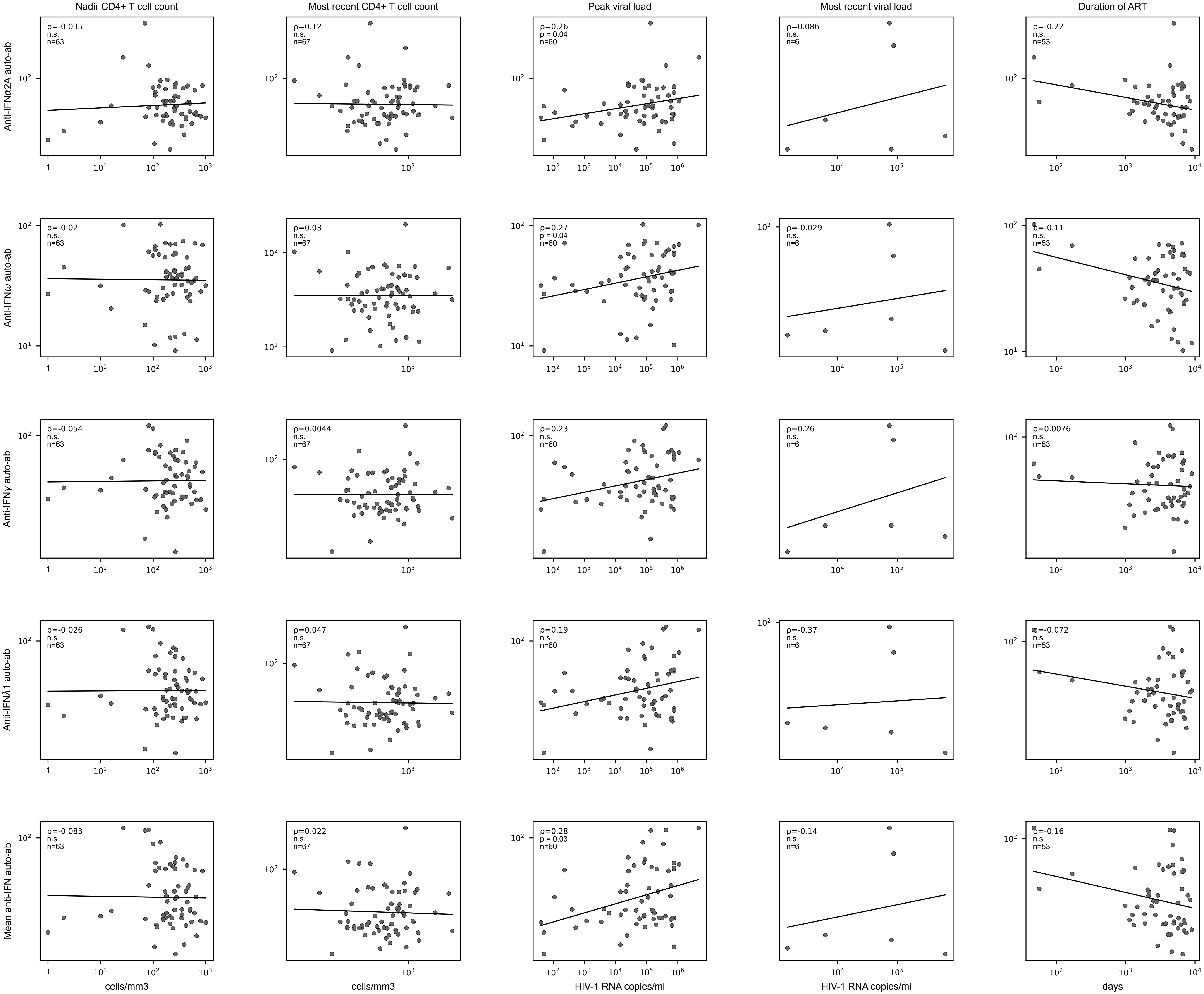

### Supplementary Figure 3

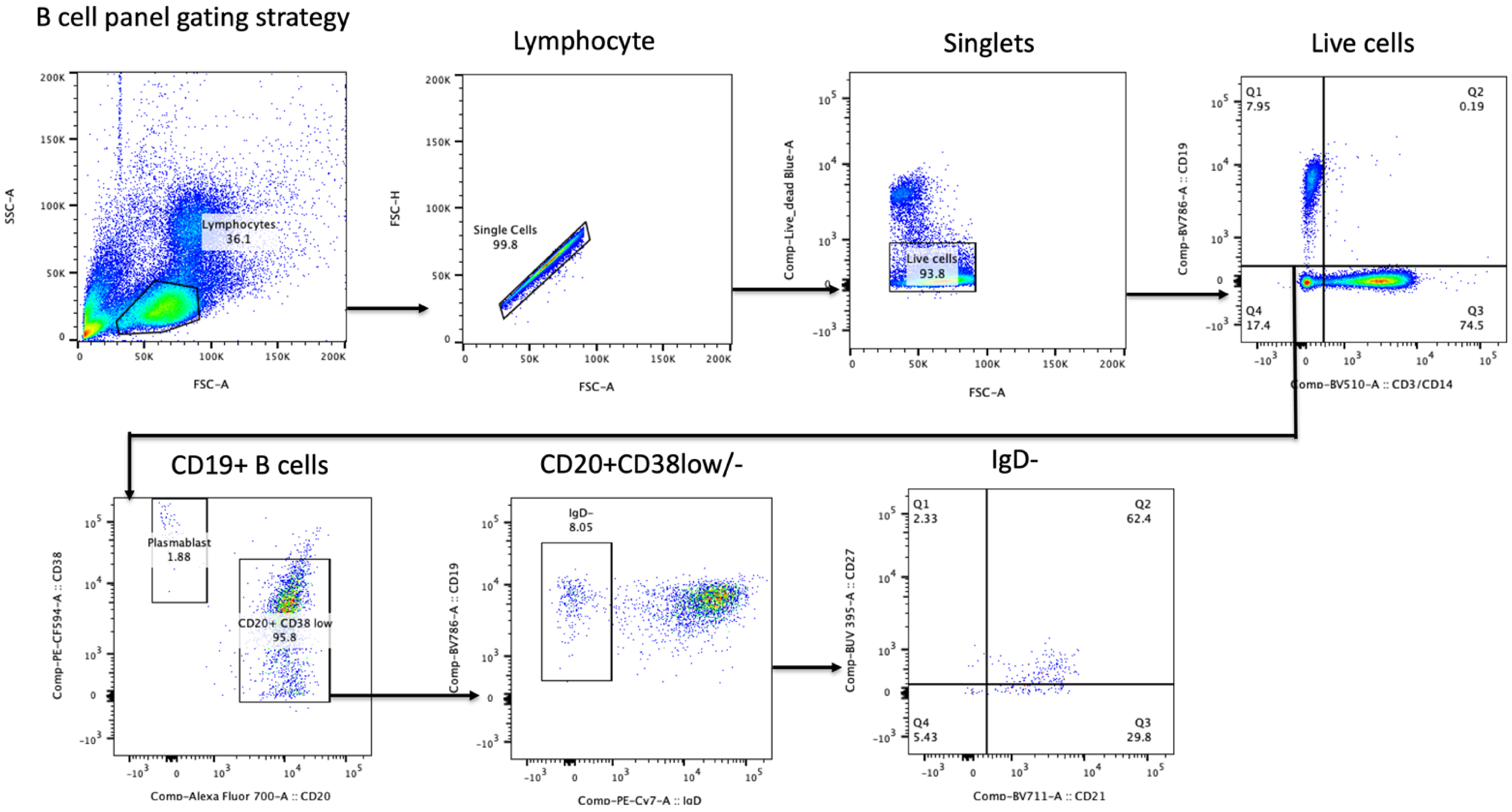

### Supplementary Figure 4

T cell gating strategy

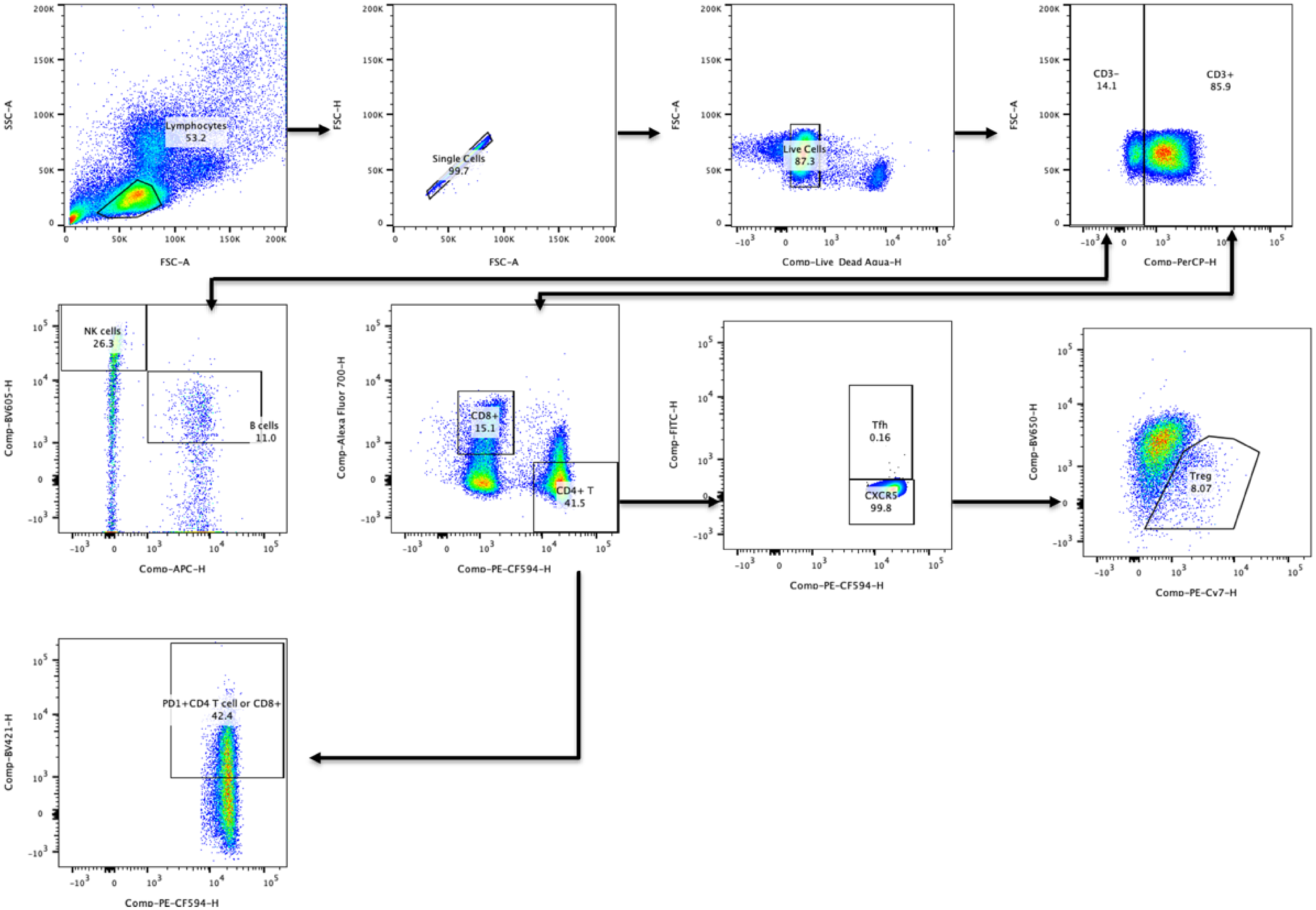
